# DrugZip: A multimodal task-agnostic drug representation

**DOI:** 10.64898/2026.12.09.772584

**Authors:** Mana Mahmoudi, Niek Brouwer, Marcel J.T. Reinders

## Abstract

Small molecules are usually represented by their chemical structure, which overlooks their interactions in a broader biological context. The Chemical Checker (CC) addresses this by characterizing drugs across 25 bioactivity spaces, yielding a 3,200-dimensionsal profile per drug. We introduce DrugZip, a method for compressing these profiles into compact, task-agnostic embeddings, and compare it with variational and denoising autoencoders. DrugZip retains the stochastic encoder of a variational autoencoder but removes the KL regularization term. On 1.23 million compounds, we find that KL-regularized models suffer from latent space collapse, whereas both DrugZip and the denoising autoencoder (AE) learn non-collapsed representations. However, despite similar reconstruction quality, DrugZip preserves substantially more of the original bioactivity-space geometry, retaining 58% of each drug’s 10 nearest neighbors compared with 19% for the denoising autoencoder. We evaluate the learned representations across drug synergy, sensitivity and transcriptional-response prediction. DrugZip achieves the highest mean AUC across three held-out-tissue synergy tiers, while other downstream evaluations show less consistent differences between representations. These findings demonstrate that avoiding collapse and achieving accurate reconstruction are not sufficient to assess drug embeddings and highlight the importance of evaluating their geometric properties alongside downstream predictive performance.

## 1 Introduction

Machine learning models that predict drug sensitivity, synergy, or transcriptional response need a numerical representation of each drug. Most models represent drugs using structural encodings [1], such as Morgan Fingerprints (MFs) [2], which are binary molecular representations of SMILES strings. Their prevalence is mainly due to their computational simplicity and the availability of large-scale SMILES databases from which MFs can be derived. The limitation of this representation, however, is that it encodes only what a molecule *is*, not what it *does*. The Chemical Checker (CC) [3, 4] addresses this by characterizing drugs across 25 bioactivity signatures, organized into five levels: chemistry (A), targets (B), networks (C), cells (D) and clinics (E). Each space is summarized as a 128-dimensional signature, yielding 3,200 features per drug. Although this is a potentially more informative representation of drugs, using it in typical prediction settings is challenging. Training sets often contain only a few dozen distinct drugs, so the number of features greatly exceeds the number of drugs (*p* ≫ *n*) and models overfit due to the curse of dimensionality [5].

To overcome this, we propose a compact task-agnostic embedding of the 25 signatures that is learned once and can be reused across tasks. Autoencoders are a natural way to learn such embeddings, and variational autoencoders additionally regularize the latent space. However, KL regularization can lead to latent space collapse, where parts of the latent space carry no information about the input [6–8]. We asked whether CC profiles can be compressed without collapse while preserving their bioactivity geometry, and whether doing so benefits downstream predictions.

We evaluated three modeling approaches to compress the full signatures of all 1,230,665 CC drugs to 128 dimensions. These approaches shared the same encoder and decoder architecture, loss, optimizer, splits, and training procedure (Fig. 1a), but differed in how the bottleneck layer was regularized: a KL prior (VAE), a fixed input noise and dropout (denoised AE), or a learned latent space noise without a prior (the final proposed DrugZip approach) (Fig. 1b).

**Fig. 1:**
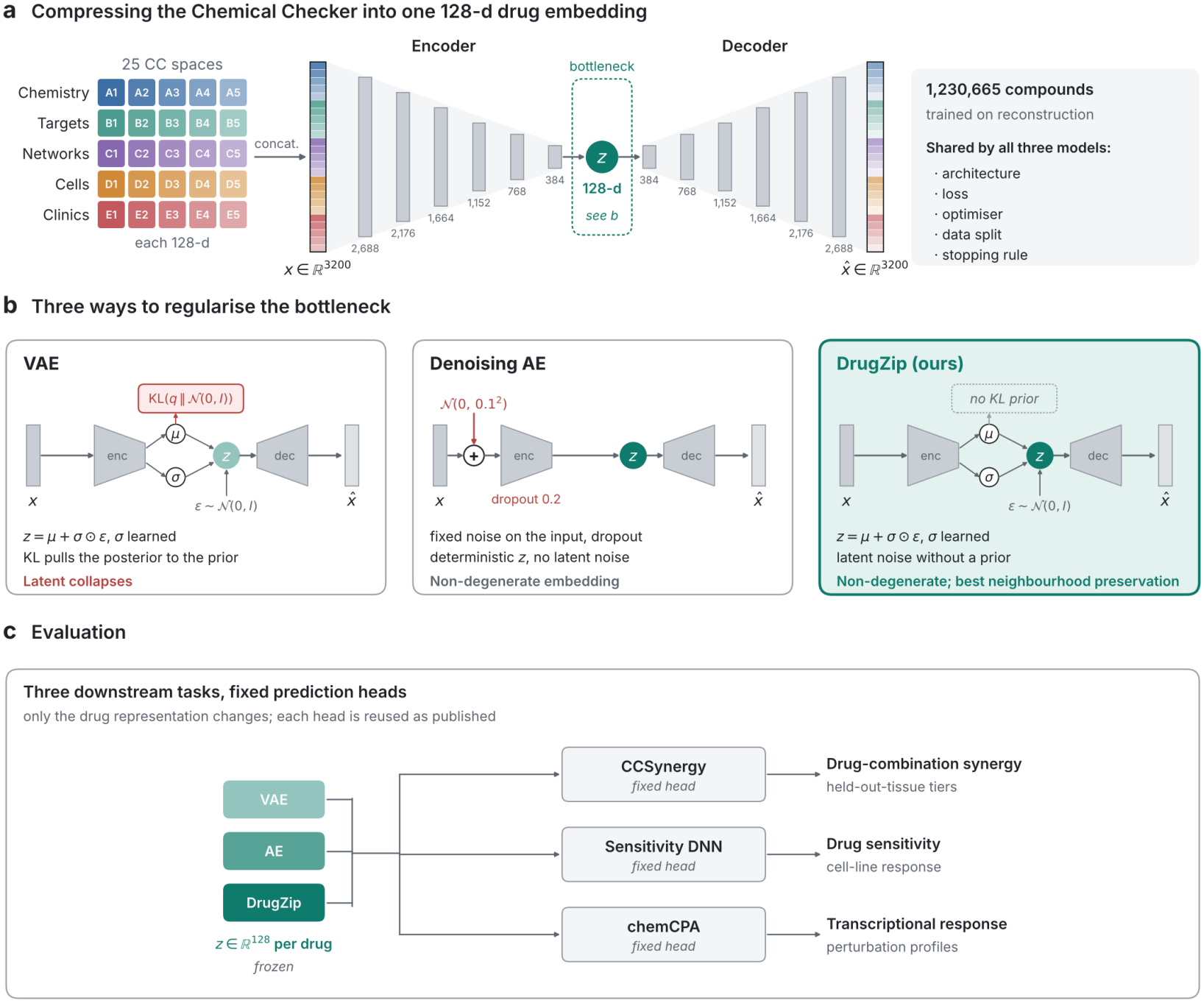
**a)** The 25 Chemical Checker spaces (levels A–E, 128-d each) are concatenated into a 3,200-d profile and compressed to a 128-d embedding by a shared encoder (3200–2688–2176–1664–1152–768–384) and a mirrored decoder, trained on 1,230,665 compounds. **b)** The three models differ only in how the bottleneck is regularised: a KL prior on a noisy latent space (VAE), fixed input noise *N* (0, 0.1^2^) and dropout 0.2 (denoising AE), or learned latent space noise without a prior (DrugZip). **c)** The 128-d embedding from each model is passed, frozen, to three fixed downstream models: CCSynergy (drug-combination synergy), a sensitivity DNN (drug sensitivity) and chemCPA (transcriptional response).

Additionally, we defined a comprehensive set of evaluation metrics to assess how the different training objectives preserved the structure of the full dataset. Although reconstruction error is the standard metric, downstream models also rely on neighborhoods and directions in the embedding space. We therefore included trustworthiness, continuity, and kNN recalls in our evaluation. We evaluated these metrics at three levels: the full dataset, each of the 25 spaces, and a subset of anti-cancer drugs [9]. Finally, we evaluated the performance of each embedding across three downstream tasks using fixed prediction heads to test their task-agnosticism (Fig. 1c).

## 2 Methods

### 2.1 Problem formulation

Drug *i* has signatures 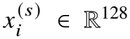 for *s* ∈ {*A*1, … , *E*5}, concatenated to *x*_*i*_ ∈ R^3200^ (no scaling). We learned *f* : R^3200^ → R^128^ on *N* = 1,230,665 compounds, split 80/20 at random (seed 42) into 984,532 training and 246,133 validation compounds.

### 2.2 Models (shared architecture, AE, VAE, DrugZip)

All models share the encoder 3200 → 2688 → 2176 → 1664 → 1152 → 768 → 384 (ReLU), a 128-d bottleneck, and the mirrored decoder with a linear 3,200-d output. The reconstruction loss is the per-drug sum of squared errors, 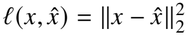.

#### VAE family (DrugZip and VAE)

Two linear heads give *µ*_*ϕ*_ (*x*) and log 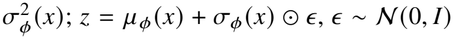, and

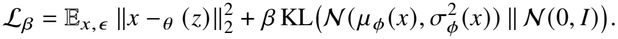

DrugZip uses *β* = 0; the VAE uses *β* = 1. In both, the embedding is the posterior mean *µ*_*ϕ*_ (*x*).

#### Denoising AE

No variance head and no sampling. Gaussian noise *N* (0, 0.1^2^) is added to the input during training and dropout (*p* = 0.2) is applied before the bottleneck; same loss.

#### Why compare these three

They differ only in where randomness enters and whether a prior is imposed. The VAE has learned noise in the latent space plus a prior. The denoising AE has fixed noise at the input and dropout, without a prior. DrugZip has learned noise in the latent space, without a prior. With *β* = 0, nothing pulls *σ*_*ϕ*_ towards 1; any noise that survives the training is noise the decoder has learned to tolerate. In practice that means nearby codes must decode to similar signatures.

#### Training

Adam, learning rate 10^−4^, batch 256, up to 500 epochs, early stopping on validation loss (patience 10, best weights restored); identical for all models.

### 2.3 Evaluation

#### Collapse

*β* ∈ {0.1, 0.5, 2.0, 5.0} and cyclical KL annealing [10, 11], all otherwise identical to DrugZip. Because every non-zero-*β* run collapsed during compression training (Sec. 3.1), we took *β* = 1 forward to the downstream tasks as the representative collapsed model and as the VAE. We did not run the other collapsed variants downstream, since a constant embedding cannot carry drug information.

#### Reconstruction accuracy

We measured reconstruction accuracy with the cosine between the original 3,200-d profile and its reconstruction, where a cosine of 1 means that the reconstruction points in exactly the same direction as the original.

#### Neighbourhood preservation

10 random subsamples of 10,000 validation compounds were drawn. In each subsample, we found the *k* nearest neighbors of every compound in the original 3,200-d profile (cosine distance) and in the 128-d embedding (Euclidean distance). kNN recall@*k* is the fraction of the original neighbors that are also neighbors in the embedding (*k* = 10 and *k* = 50); a random embedding scores about 0.001 at *k* = 10 (which is from *k* /(*n* − 1)). Trustworthiness and continuity [12] (*k* = 10, on 4,000 compounds per subsample) also take into account how far a mismatched neighbor moves in the ranking. Trustworthiness penalizes compounds that become neighbors in the embedding while they were far apart in the original space; continuity penalizes original neighbors that end up far apart in the embedding. Both are 1 for a perfect embedding and about 0.5 for a random one.

#### Global structure

RSA is the Spearman correlation between all pairwise distances in the original space and in the embedding (1,500 compounds per subsample). For cluster agreement, we clustered both spaces into 50 clusters with *k*-means and computed the adjusted mutual information (AMI) between the two clusterings, which is 1 for identical clusterings and 0 for chance agreement.

### 2.4 Downstream evaluation

For each task, the downstream model, hyperparameters, and splits were fixed; only the drug input changed.

#### Synergy

CCSynergy [13] predicts whether a pair of drugs acts synergistically in a given cancer cell line, i.e. whether the combination is more effective than expected from the two drugs alone. We use the Sanger combination screen [9] (62 drugs; binary label, 7.32% of the drug pair–cell line triplets synergistic). The input is the concatenation of the two drug vectors and a 100-d signaling pathway dependency profile of the cell line derived from DepMap [14] (“Cell5” in [13]), passed through a network with three hidden layers (2000–1000–500); we report the test AUC.

#### Sensitivity

a deep neural network predicts how strongly a single drug inhibits a cancer cell line, measured as ln (IC50), the log of the drug concentration that reduces cell viability by half, from the Genomics of Drug Sensitivity in Cancer (GDSC) database [15] (219 drugs). The input is the concatenation of the drug vector and a 100-d gene-expression profile of the cell line, passed through three hidden layers (1024–512–256) with ReLU, batch normalization and dropout, and a linear output; we report the test *R*^2^.

#### Transcriptional response

chemCPA [16] predicts the gene-expression profile of single cells after treatment with a drug at a given dose. It encodes each cell into a basal state that is made independent of the drug by an adversary, and then adds a drug embedding scaled by a learned dose–response function. We replace chemCPA’s drug embedding with each drug representation and train on a subset of sci-Plex [17] (180 drugs, LINCS genes) without pretraining, evaluating on drugs held out from training (OOD split); We did not tune the hyperparameters per drug input. Instead, we sampled 10 configurations (h0–h9) once and trained chemCPA on each drug input under each configuration, resulting in 50 runs that differed only in the drug embedding and configuration (seed 1337, 500 epochs, no pretraining). The configurations varied the adversary (depth, width, learning rate, weight decay, number of steps, penalty and regularisation weights) as well as the learning rate and weight decay of the autoencoder and the dosers. We report the OOD *R*^2^ and the perturbation disentanglement.

##### Splits

Table 1 summarizes the splits across the downstream tasks.

**Table 1:** Data splits of the downstream tasks.

| Task | Split | Cross-Validation on | Repeats |
|---|---|---|---|
| Synergy | CV1 | Seen drugs, seen tissues | 5 folds |
| Synergy | CV2-T1/2/3 | Seen drugs, unseen tissues | 5 folds |
| Synergy | CV4 | Unseen drugs, seen tissues | 5 folds |
| Sensitivity | CV1 | Seen drugs, seen cells | 10 folds |
| Sensitivity | CV2 | Seen drugs, unseen cells | 10 folds |
| Sensitivity | CV3 | Seen drugs, unseen cancer types | 10 folds |
| Sensitivity | CV4 | Unseen drugs, seen cells | 10 folds |
| Transcr. response | OOD | Out of Distribution Drugs | 10 tunings |

### 2.5 Baselines

Morgan fingerprint, radius 2, 1,024 bits (MF1024; structure only); one-hot drug identity (OHE); PCA-128 (top 128 PCs of the 3,200-d concatenation, 54% of variance); and the uncompressed 3,200-d concatenation (as the ceiling for intrinsic measures only).

We included PCA-128 as a linear baseline, but aimed to make a non-linear compression to suit the Chemical Checker better, because the relations between the 25 spaces are themselves learned non-linearly. The CC uses deep neural networks to infer the signatures of a compound in one space from its signatures in the other spaces [4]. Deep autoencoders have also been shown to reconstruct high-dimensional data more accurately than PCA at the same code size [18].

## 3 Results

### 3.1 A non-zero KL weight collapses the latent space

We first observed the collapse of the VAE in its training curves as a posterior collapse: a degenerate training outcome in which the encoder learns to ignore the input and maps every drug to the same approximate posterior. This leads to satisfying the KL term at the cost of producing an uninformative latent space [7]. Therefore, before evaluating how well the embeddings preserved information about the Chemical Checker profiles, we assessed the variance of the embeddings to check whether each model used its latent space at all, i.e. whether different compounds received different embeddings. The total variance of the 128-d embedding over all 1,230,665 compounds was 3 × 10^−10^ for the VAE, against 10.8 for DrugZip and 10.4 for the AE. This confirmed that the VAE collapsed, yielding nearly identical embeddings for all drugs. The same collapse occurred for all other non-zero values of *β* and with cyclical KL annealing, whereas DrugZip and the AE did not collapse.

### 3.2 DrugZip and AE reconstruct profiles equally well

Next, we assessed how well each model reconstructed the 3,200-d profile of a drug from its 128-d embedding (Fig. 2). As expected, the VAE performed poorly, and the cumulative distribution curve lies far to the left: 90% of the drugs had a cosine between 0.13 and 0.32, and none exceeded 0.48. DrugZip and the AE performed equally well, with median cosine values of 0.89 and 0.87, respectively. The gap between the two models was largest in the lower end of the tail: 39% of the drugs had a cosine below 0.85 with the AE, compared to 17% with DrugZip. Comparing all individual drug pairs showed that DrugZip outperformed the AE for 99% of drugs. However, the mean difference in cosine similarity was only 0.024, showing that, based on reconstruction accuracy, the two models were nearly equivalent.

**Fig. 2:**
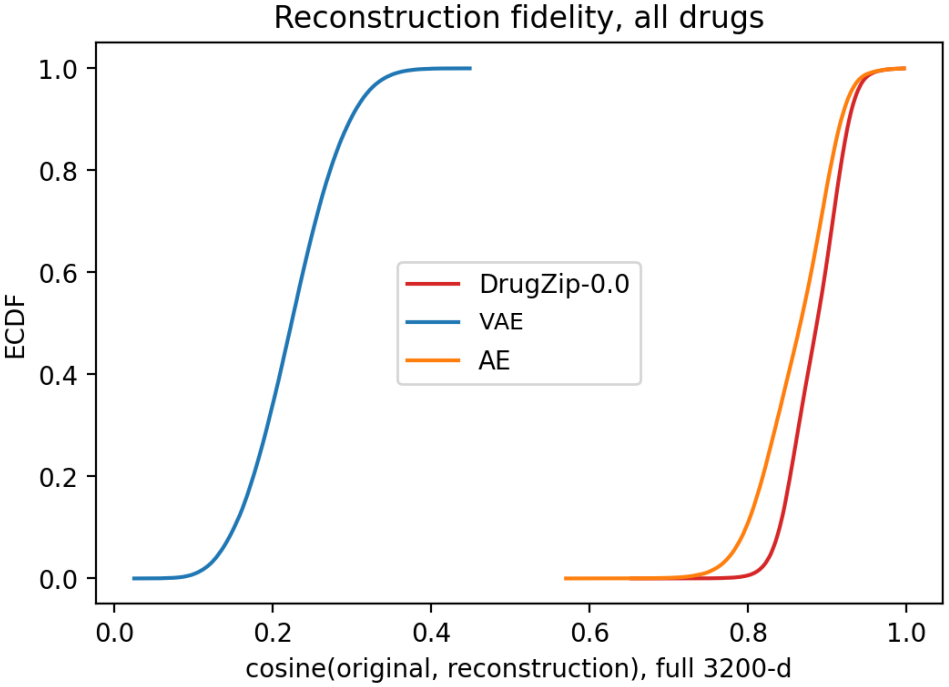
Reconstruction quality of the three models. Cumulative distribution of the cosine between each drug’s 3,200-d profile and its reconstruction, over all 1,230,665 drugs. A curve further to the right means better reconstructions.

### 3.3 Geometry separates the models clearly

Reconstruction accuracy is measured per compound: it indicates whether a drug profile can be recovered from its embedding, but not whether similar compounds receive similar embeddings. A non-linear decoder can recover the profiles even from an embedding in which the distances between compounds are distorted. Downstream models, however, see only the embedding and rely on these distances: what a model learns for one drug can carry over to a similar drug only if the two have similar embeddings. We therefore also measured how well the neighborhoods of the original profiles were preserved in the embedding space.

In contrast to reconstruction accuracy, neighborhood measurements separated DrugZip clearly from the AE (Table 2). DrugZip retained 58.5% of the 10-nearest neighbors for each drug, 3.1 times more than the AE (19.1%). For the 50-nearest neighbors, this was 49% compared to 13%. Its higher trustworthiness (0.98 vs. 0.85) and continuity (0.99 vs. 0.79) showed that neighbors lost by DrugZip mostly stayed close by, and that drugs that took their place were also close in the original space. For the AE, both kinds of mismatch were larger.

**Table 2:** Dataset-level intrinsic measures (validation drugs; mean of 10 subsamples, all 95% CIs < 0.01 for the bounded measures). Concat-3200 is the uncompressed input and is a reference, not a competitor. ↑: higher is better.

| Measure | Concat-3200 | DrugZip | AE | VAE (*β*=1) |
|---|---|---|---|---|
| kNN recall@10 (full space) ↑ | – | **0.585** | 0.191 | 0.002 |
| kNN recall@50 (full space) ↑ | – | **0.49** | 0.13 | 0.006 |
| Trustworthiness ↑ | – | **0.98** | 0.85 | 0.51 |
| Continuity ↑ | – | **0.99** | 0.79 | 0.52 |
| RSA (Spearman) ↑ | 1.00 | **0.37** | 0.00 | 0.07 |
| Cluster AMI (*k*=50) ↑ | 1.00 | **0.58** | 0.17 | 0.01 |

The VAE embedding space did not retain the structure of the input (Table 2). The recall@10 against the full CC space was 0.002. Similarly, the trustworthiness (0.51) and continuity (0.52) were those of a random embedding, and the cluster AMI was only 0.01.

DrugZip also outperformed the AE in all 25 spaces individually, reaching 73–100% of the reference recall against 31–76% for the AE, while the VAE stayed at chance everywhere (Fig. 3). DrugZip was closest to the reference at level A and in D2 and D4 (≥95%), and lost the most in B4, B5, and C3–C5 (73–77%), the redundant spaces where the reference recall was highest. Its absolute gain over the AE was largest in the B and C spaces, so the gain is not evenly spread over the spaces (normalized entropy of the per-space recall 0.983 for DrugZip vs. 0.992 for the AE). The decoder output showed the same pattern, with a per-space recall@10 of 0.44–0.69 for DrugZip and 0.28–0.59 for the AE.

**Fig. 3:**
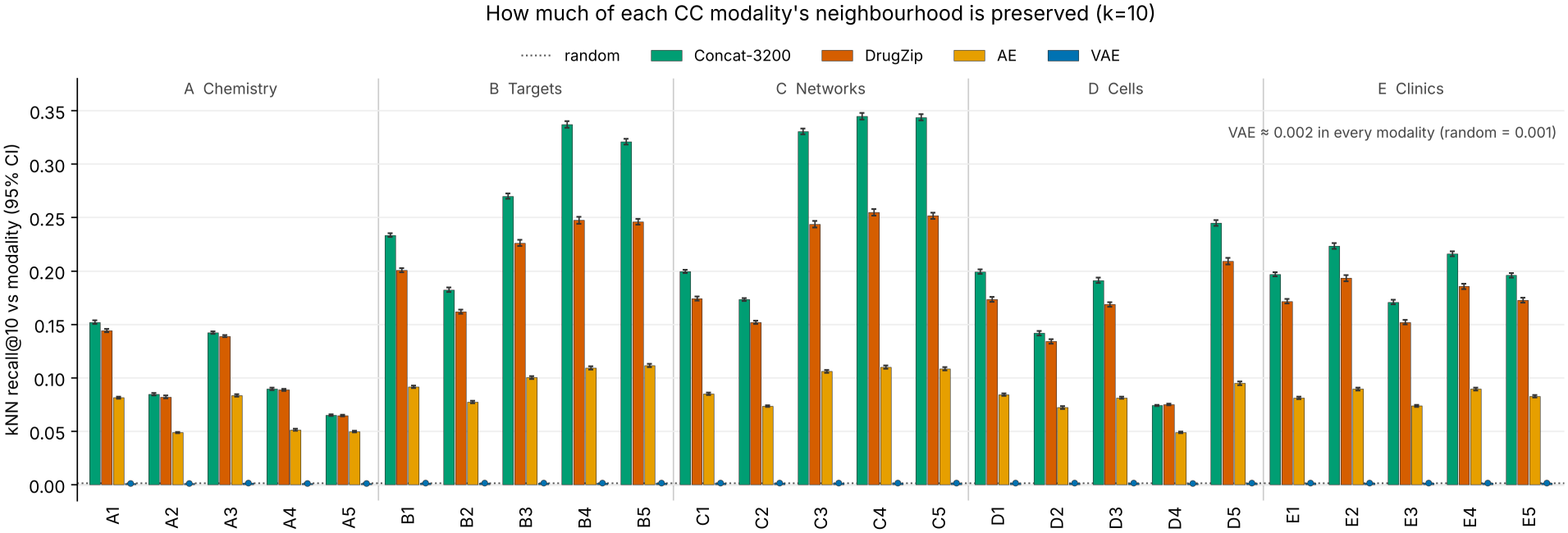
Per-space neighborhood preservation. For each CC space, recall@10 of the 128-d embedding against the 10 nearest neighbors in that space (95% CI over 10 subsamples). Concat-3200 (green) is the uncompressed 3,200-d input and gives us a reference: how much of each space’s neighbourhood survives in the uncompressed 3,200-d concatenation. The dotted line is chance at 0.

Since the downstream tasks involve only a small set of drugs, we checked whether this result also held for the 62 drugs in the Sanger data [9]. For these drugs, we searched for neighbors among all 1.23M compounds, so the values are not directly comparable to those in Table 2. DrugZip retained 58% of the 10 nearest neighbors of these drugs, against 30% for the AE and 0% for the VAE, and it had the higher recall in 24 of the 25 spaces (in C3 the two models are equal).

### 3.4 DrugZip gives the best held-out-tissue synergy prediction

To test whether the embeddings are task-agnostic, we used all generated 128-d embeddings, together with OHE, MF1024 and PCA-128 (see Methods section 2.5), as drug input to three downstream models (Fig. 1c). Within each task, the model, hyperparameters, cell representation, and splits were identical for all inputs, so only the drug representation changed.

Because the collapsed VAE produced the same embedding for every drug, it carried no drug-specific information, which SHAP confirmed (0% attribution to its drug features across all 30 synergy and 4 sensitivity runs). Its performance therefore shows how well each downstream model can predict without any drug information, using only the other inputs such as the cell line. If the VAE performs well on a split, the choice of drug representation does not matter there, so that split cannot be used to meaningfully compare representations. If the VAE drops to chance, the predictions are influenced by the drug input, which makes that split a good test of drug representations.

On the seen drugs, seen cells split (CV1, see Table 1), all real drug inputs performed within 0.012 AUC of each other (0.853–0.865), and none of the paired differences were significant after Holm correction (Table 3). Since the test drugs also occurred in the training set, a one-hot identity already sufficed here. The VAE reached 0.63, so the drug input added about 0.23 AUC, but its type hardly mattered.

**Table 3:**
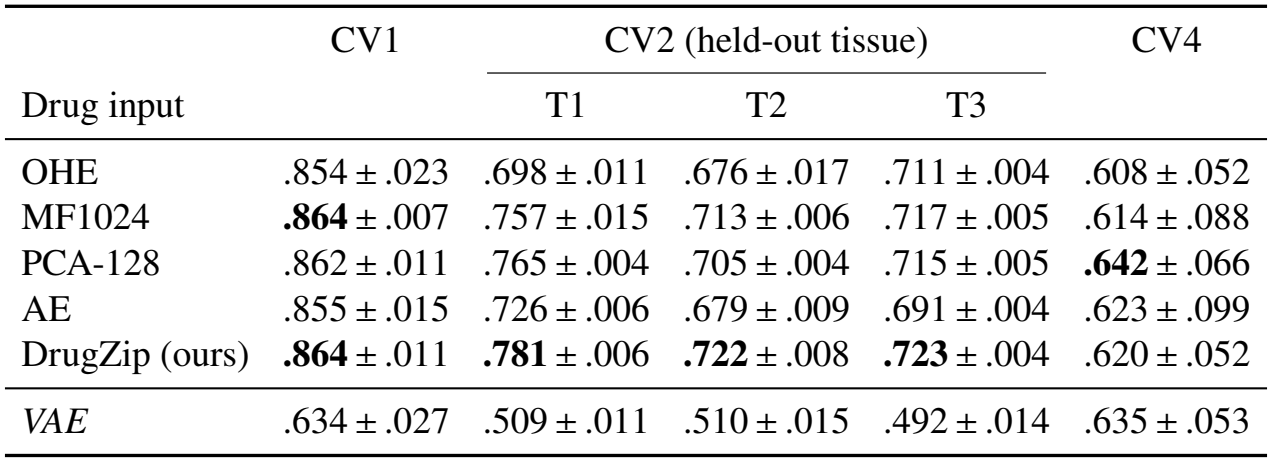
Synergy (CCSynergy, Sanger, Cell5 cell representation): test AUC, mean ± s.d. over the 5 shared folds. Only the drug input changes. Bold: best drug representation in each column (ties at three decimals are both bold). Splits definitions: Table 1.

The held-out-tissue splits (seen drugs, unseen cells, CV2-T1/T2/T3, see Table 1), in which one tissue type was excluded from training and used for testing, were more discriminative. Here the VAE dropped to chance (0.49–0.51), so the predictions depended entirely on the drug input. DrugZip achieved the highest mean AUC in all three tiers (0.781, 0.722 and 0.723). It outperformed the AE by 0.032–0.055 AUC in all 15 folds (*p*_Holm_ ≤ 0.012) and OHE in all three tiers (significant). It also outperformed PCA-128 (by 0.008–0.017 AUC) and MF1024 in 14 of 15 folds, although these differences were not significant after Holm correction (Table 4).

**Table 4:** Synergy (Cell5): AUC of DrugZip minus the AUC of each baseline, averaged over the 5 folds. In parentheses: the number of folds in which DrugZip has the higher AUC. Bold: significant difference (paired *t*-test over folds, *p* < 0.05 after Holm correction [19] for the 20 comparisons in this table). Split definitions: Table 1.

|  | CV1 | CV2 (held-out tissue) |  |  | CV4 |
| Comparison |  | T1 | T2 | T3 |  |
|---|---|---|---|---|---|
| DrugZip − OHE | +.010 (2/5) | **+.082 (5/5)** | **+.046 (5/5)** | **+.013 (5/5)** | +.011 (3/5) |
| DrugZip − MF1024 | +.000 (3/5) | +.023 (5/5) | +.008 (5/5) | +.006 (4/5) | +.006 (3/5) |
| DrugZip − PCA-128 | +.002 (3/5) | +.016 (5/5) | +.017 (5/5) | +.008 (4/5) | −.023 (1/5) |
| DrugZip − AE | +.009 (3/5) | **+.055 (5/5)** | **+.043 (5/5)** | **+.032 (5/5)** | −.003 (2/5) |

On CV4, in which the test drugs were not seen during training (Table 1), the drug representations differ by at most 0.034 AUC (0.608–0.642), which was small relative to the fold-to-fold variation (s.d. 0.05–0.10), and no paired difference was significant. Although the VAE gives every drug the same embedding, it reached an AUC of 0.635, higher than every drug representation except PCA-128. This AUC therefore comes from the cell-line features alone: the model learns which cellular contexts show synergy more often, which carries over to unseen drugs from seen tissues. Since no drug representation improved on this, CV4 could not distinguish between them.

In terms of PR-AUC the ranking was less clear: DrugZip was best on T2 and 0.002 below the best on T3, whereas on T1 MF1024 was best (0.342 against 0.300 for DrugZip and 0.302 for PCA-128). For all experiments, each drug feature took its share of about a third of the SHAP attribution, whereas the VAE attributed a SHAP of 0 for each drug, leaving 100% of the decision power to the cell line.

### 3.5 Differences on sensitivity and transcriptional response are less consistent

Next, we used the same embeddings as drug input to a DNN that predicts the sensitivity of a cell line to a single drug (see Methods 2.4). With *R*^2^ ≤ 0.064 for the VAE on CV1–CV3, the drug input explained most of the variance in this task. No representation was consistently best (Table 5). MF1024 had the highest *R*^2^ on CV1 and CV2 (0.863 and 0.681), where DrugZip ranked second (0.846) and third (0.659), whereas DrugZip was best on CV3 (0.761, 0.027 above MF1024). Compared with the AE, DrugZip performed better on CV1 and CV3 (+0.030 and +0.055) but not on CV2 (−0.018). On CV4, all real inputs yielded a negative *R*^2^ and the VAE performed best (0.083): adding drug information makes the predictions worse than ignoring the drug, so this split was not informative for comparing representations. On CV1–CV3, the drug features received 59–71% of the SHAP attribution for MF1024, AE and DrugZip, and 30% for OHE.

**Table 5:**
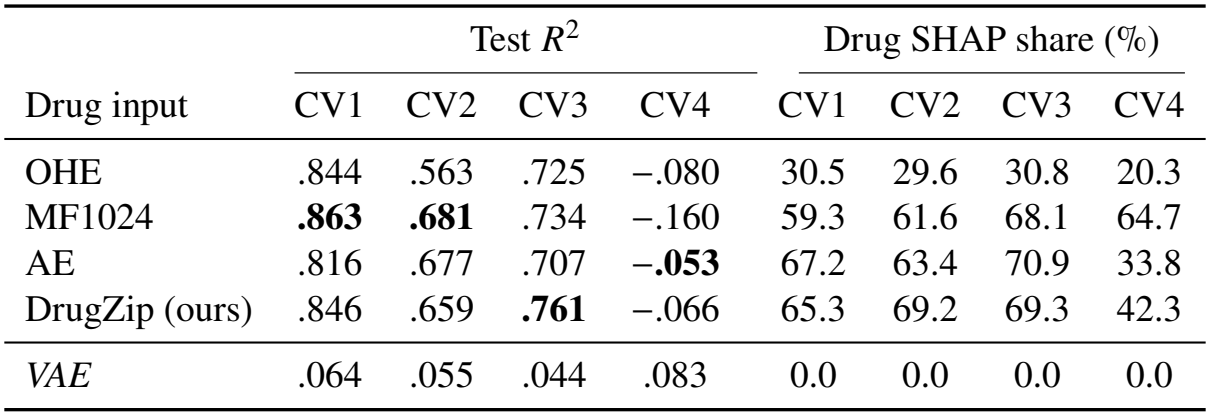
Sensitivity (DNN, hidden size 1024): test *R*^2^ (coefficient of determination) and share of SHAP attribution on the drug features. One run per cell, except OHE on CV1 (mean of 3 runs, s.d. 0.003). Bold: best drug input.

|  | Test *R*<sup>2</sup> |  |  |  | Drug SHAP share (%) |  |  |  |
| Drug input | CV1 | CV2 | CV3 | CV4 | CV1 | CV2 | CV3 | CV4 |
|---|---|---|---|---|---|---|---|---|
| OHE | .844 | .563 | .725 | −.080 | 30.5 | 29.6 | 30.8 | 20.3 |
| MF1024 | **.863** | **.681** | .734 | −.160 | 59.3 | 61.6 | 68.1 | 64.7 |
| AE | .816 | .677 | .707 | −**.053** | 67.2 | 63.4 | 70.9 | 33.8 |
| DrugZip (ours) | .846 | .659 | **.761** | −.066 | 65.3 | 69.2 | 69.3 | 42.3 |
| *VAE* | .064 | .055 | .044 | .083 | 0.0 | 0.0 | 0.0 | 0.0 |

Finally, we used the embeddings as drug input to chemCPA, which predicts the transcriptional response of cells to a drug, trained with each of the 10 shared hyperparameter (see Methods 2.4). Table 6 reports the three best configurations (h7–h9), which were the same for every input. Because they were selected on the best OOD *R*^2^, their absolute values are optimistic, but the selection was identical for all inputs. With these configurations, all inputs lay within 0.006 of each other (0.763–0.769), and the VAE (0.763) performed on par with OHE, indicating that chemCPA reached this accuracy without any drug information. The perturbation disentanglement was likewise similar for all inputs (0.093–0.098). On this split, the drug representation therefore made no measurable difference.

**Table 6:** Transcriptional response (chemCPA, sci-Plex subset, 180 drugs, OOD split, no pretraining). All inputs were trained with the same 10 hyper-parameter configurations. Top-3: configurations h7–h9, which we re the best three for every input; mean ± s.d. over these three. All 10: mean ± s.d. and range over the 10 configurations. Perturbation disentanglement: lower is better and in bold. One seed.

|  | Top-3 configurations |  |  | All 10 configurations |  |
| Drug input | OOD *R*<sup>2</sup> | Test *R*<sup>2</sup> | Pert. disent. ↓ | OOD *R*<sup>2</sup> | Range |
|---|---|---|---|---|---|
| OHE | .763 ± .003 | .663 ± .016 | .096 | .549 ± .156 | .385–.767 |
| MF1024 | .765 ± .009 | **.671** ± .006 | .095 | .554 ± .149 | .422–.774 |
| AE | **.769** ± .010 | .670 ± .009 | .095 | **.565** ± .162 | .334–.777 |
| DrugZip (ours) | .768 ± .009 | .669 ± .008 | **.093** | .564 ± .149 | .398–.777 |
| *VAE* | .763 ± .006 | .669 ± .008 | .098 | .564 ± .142 | .423–.771 |

## 4 Discussion

Drug response models need representations that capture what a drug does and are compact enough for datasets containing only a few dozen drugs. The Chemical Checker provides the first but not the second. This motivated us to compress its profiles of 1.23M compounds into a single task-agnostic embedding.

We compared three ways to regularize the bottleneck of the same autoencoder. At the KL weights we tested, including with cyclical annealing, the VAE collapsed, consistent with earlier work on posterior collapse [7, 10]. DrugZip and the denoising AE both avoided collapse and reconstructed the profiles with similar accuracy, yet DrugZip preserved three times as many nearest neighbors. Equal reconstruction accuracy can therefore hide very different latent geometry, and a regularizer that makes reconstruction robust does not necessarily produce embeddings whose distances are meaningful. Only neighborhood metrics revealed this difference.

Because posterior collapse made the VAE embed all drugs almost identically, we used its embeddings as a constant-embedding control. This control showed which tasks and splits actually rely on the drug representation. On the held-out-tissue splits in synergy prediction, the control performed close to chance. DrugZip achieved the highest AUC, significantly above the AE, which likely reflects its better neighborhood preservation. On the remaining splits, differences were small. All inputs performed similarly on synergy CV1, and no representation was consistently best for sensitivity. Surprisingly, on most tasks, including synergy CV4, sensitivity CV4, and chemCPA, the constant-embedding control matched or exceeded the real embeddings. This indicates that models made little use of drug information for these tasks. We therefore recommend that future studies comparing drug representations report a constant-embedding control.

Together, these results show that in drug response prediction tasks, a drug embedding is only useful if the neighborhood structure is preserved, and that this matters only for tasks that actually use the drug. Reconstruction accuracy captures neither, so drug embeddings should be evaluated with neighborhood metrics and against a constant-embedding control. DrugZip meets both criteria. It preserves the bioactivity neighborhoods of the full Chemical Checker across 1.23M compounds and outperforms the control when drug information matters. Because it is learned once and reused across tasks, DrugZip provides a single drug representation for drug-response modeling.

## 5 Code Availability

Source code is available at https://github.com/mnmred/drugzip.

